# Cellular contractility regulates permeability and formation of human blood–brain barrier

**DOI:** 10.64898/2026.12.11.772755

**Authors:** Miao Huang, Calla Litteken, Rayyan Hashim, Taher Saif

## Abstract

Blood–brain barrier (BBB) dysfunction in neurological disease is associated with altered cellular contractility, yet its contributions to barrier disruption and vascular formation in three-dimensional human networks remain unclear. Here, we investigated the role of contractility in the formation and function of the BBB using a self-assembled, perfusable BBB model comprising primary human brain endothelial cells, pericytes, and astrocytes. In the mature BBB, the pharmacological activation of contractility increased BBB permeability and induced irregular VE-cadherin junctions, with junctional separation at a higher dose. Acute pharmacological inhibition of contractility produced no detectable change in permeability. During network formation, however, contractility inhibition had stage-dependent effects: early treatment impaired tube organization and reduced perfusable connections, whereas late treatment preserved vessel morphology and increased perfusable connections. These findings support distinct roles for contractility-related signaling during vascular assembly and barrier maintenance, highlighting treatment timing as an important consideration for engineering BBB networks and investigating mechanical contributions to cerebrovascular dysfunction.

## Introduction

The blood-brain barrier (BBB) is the specialized vascular interface that controls exchange between blood and brain tissue. It maintains the extracellular environment needed for neural function and restricts entry of circulating substances and cells. Its endothelial layer combines tight junctions with low vesicular transport [1, 2]. Pericytes, astrocyte endfeet, and the vascular basement membrane support this barrier within the neurovascular unit [3].

BBB dysfunction accompanies neurological injury and disease. Barrier leakage increases in the aging human hippocampus and is greater in mild cognitive impairment [4]. It also contributes to pathology in experimental inflammatory demyelination and ischemic stroke [5, 6]. Molecular studies have identified several mechanisms that control barrier formation, maintenance, and repair. Wnt/β-catenin signaling links CNS angiogenesis to BBB differentiation [7]. Pericyte deficiency increases endothelial transcytosis, whereas astrocytic VEGF-A promotes inflammatory barrier disruption [3, 5]. Astrocyte-dependent Wnt signaling can also support vascular repair after ischemia [6].

BBB cells encounter forces from blood flow, the surrounding matrix, and neighboring cells. Actomyosin contractility transmits tension to cell–matrix adhesions and cell–cell junctions. Matrix stiffening can increase contractility and compromise the endothelial barrier [8]. Disease-associated stimuli also engage contractile signaling. In a human brain endothelial–astrocyte coculture, oxygen–glucose deprivation increased RhoA–ROCK signaling, myosin light chain phosphorylation, and barrier leakage [9]. In experimental ischemic stroke, ROCK–myosin light chain signaling and endothelial cytoskeletal reorganization contributed to early BBB disruption [10]. RhoA activation was also detected in amyloid-β-treated brain endothelial cells and brain capillaries of 5XFAD mice, with RhoA–ROCK inhibition alleviating barrier disruption in the cell model [11]. These findings implicate contractility-related pathways in BBB dysfunction, but do not directly quantify cellular force.

Vascular formation poses a related but distinct mechanical problem: endothelial cells must assemble contacts, change shape, and open connected lumens before they can sustain a barrier. In the developing mouse aorta, coordinated VE-cadherin organization and actomyosin-dependent cell-shape changes contribute to lumen formation [12]. In the CNS, angiogenesis is coupled to barrier differentiation [7], and vascular repair is important after ischemic injury [6]. Conversely, suppressing tumor-associated vascularization can restrict tumor growth, as demonstrated by VEGF blockade in experimental tumors, including glioblastoma [13]. These different settings motivate defining when contractility supports vascular assembly and when it may compromise an established network. They also suggest that the consequences of a contractility-directed intervention may depend on its timing.

Mechanical cues also regulate BBB properties in vitro. Conditions associated with lower contractility improve ZO-1 continuity in human brain endothelial monolayers [14], and substrate stiffness alters barrier resistance in an iPSC-derived BBB-like model [15]. In a compliant 3D BBB model, flow-induced shear stress and cyclic strain promote tight junction formation [16]. These findings motivate a complementary question: how does cell-generated contractility regulate permeability in a self-assembled human BBB network? In particular, the contribution of physical tension at cell contacts remains difficult to separate from changes in the expression or post-translational modification of junctional and other barrier-regulating proteins downstream of contractility pathways. Whether network formation and established barrier function have different contractility requirements also remains unresolved.

To investigate the role of cellular contractility in BBB function and formation, we used an established self-assembled human BBB platform [17, 18]. Endothelial cells, pericytes, and astrocytes form perfusable microvascular networks within a 3D matrix. We perturbed contractility-related pathways in established networks and during defined windows of network formation, and measured dextran permeability, endothelial adherens-junction geometry, and perfusable connections to the medium channels. This approach tests the consequences of pharmacological perturbation without directly measuring cellular force.

## Results

### 1 Establishment of a perfusable human BBB microvascular model

We generated 3D microvascular networks by co-culturing human endothelial cells, astrocytes, and pericytes in fibrin within a microfluidic device [17, 18]. Cells were maintained in VEGF-supplemented medium under hydrostatic pressure created by difference of 100 µL of culture medium (∼50 Pa). Networks formed by day 4 and were maintained to day 7 for barrier measurements (Fig. 1A)

**Figure 1.**
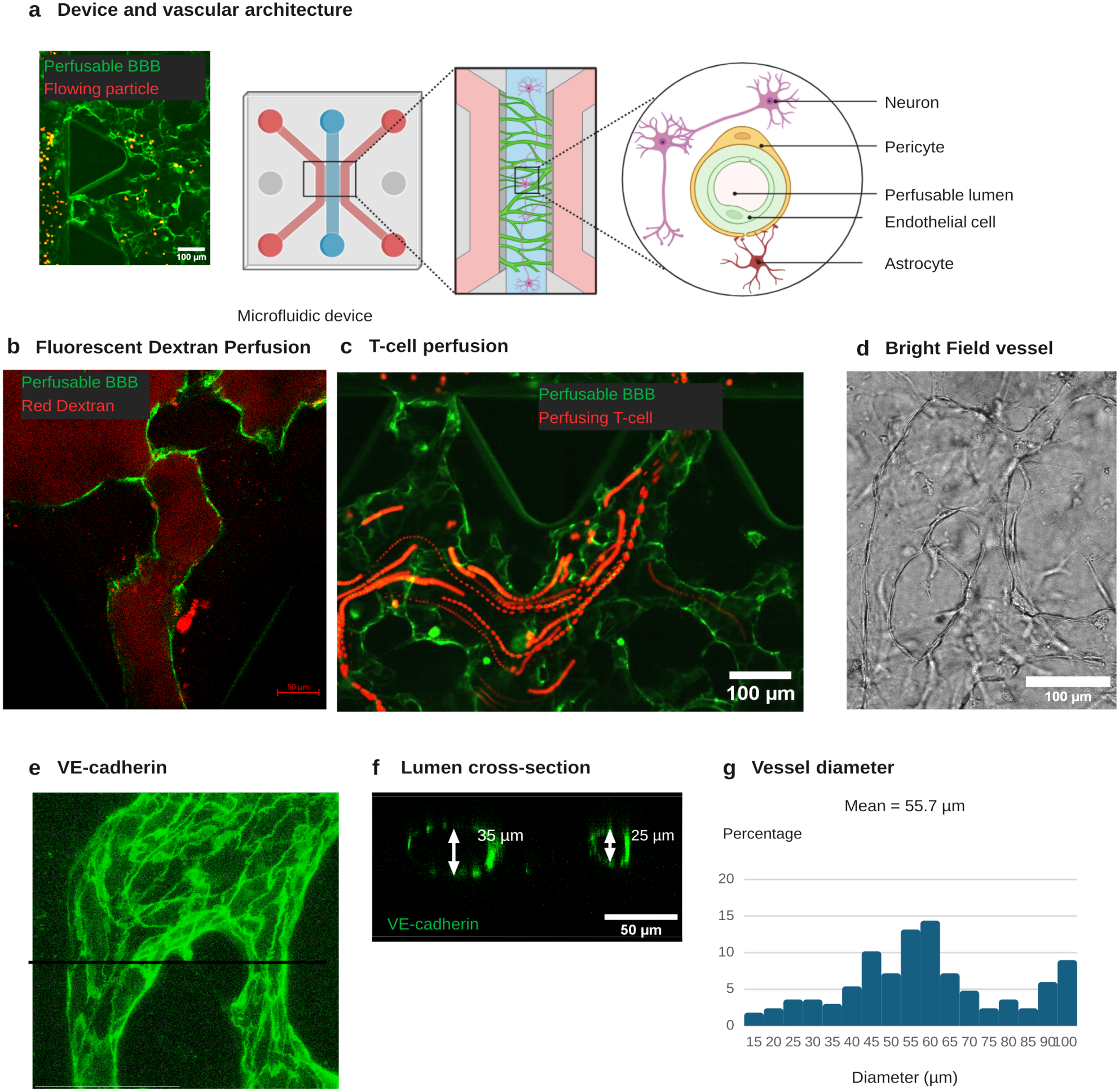
A perfusable human BBB microvascular model.

To assess whether there is perfusable vessel, we perfused fluorescent dextran and fluorescently labeled T cells into the network (Fig. 1B&C). Brightfield and orthogonal confocal sections and 3D reconstructions showed hollow endothelial lumens (Fig. 1D–F). Mean vessel diameter was 55.7 μm across 3 independently prepared chips. The vessels were larger than typical brain capillaries, which are approximately 7–10 μm in diameter [17].

We assessed barrier function by measuring apparent dextran permeability. Fluorescent dextran (10 kDa) was perfused through the network, and permeability was calculated from the increase in extravascular fluorescence, the lumen-to-gel intensity difference, and vascular geometry using the method of Hajal et al. [18].

Published mouse measurements provide a tracer-matched benchmark. In young mice, 40-kDa dextran permeability was (1.01 ± 0.21) × 10^−7^ cm/s by single-microvessel imaging and (1.85 ± 0.52) × 10^−7^ cm/s by volume imaging (mean ± SE) [19]. Hajal et al. reported benchmarks of in vitro human BBB model at approximately 1.0 × 10^−6^ cm/s for 10-kDa dextran in the microdevice, attributed in part to side-channel diffusion [18]. Our permeability measured in AIM-chip is slightly 1.7–fold higher than the matched micro-device measurement although same order of magnitude.

### 2 Pharmacological activation of contractility increases BBB permeability

We hypothesized that promoting contractility would increase permeability in established BBB networks. Matrix stiffening and ischemic or amyloid-β-associated stimuli engage contractility-related pathways and compromise endothelial barriers [8, 9, 10, 11]. Mechanistically, RhoA–ROCK signaling promotes myosin light chain phosphorylation, including through inhibition of myosin phosphatase, thereby favoring actomyosin contraction. Tension transmitted to endothelial contacts can then promote junction remodeling and, if junctional cohesion is insufficient, gap formation [9, 10, 20]. We therefore tested whether an acute contractility-promoting perturbation altered permeability in the self-assembled network.

We measured the same vascular regions through a sequential dextran perfusion–washout–reperfusion– washout/treatment–reperfusion assay (Fig. 2A). The first dextran perfusion and washout are designed to make sure the control group and treatment group have a similar dextran history and background, thus the measurements are comparable. Calyculin A (1 nM) was then applied during the second washout for 10 min before the third perfusion. Calyculin A inhibits PP1 and PP2A and can promote myosin light chain phosphorylation and contraction [21, 22].

**Figure 2.**
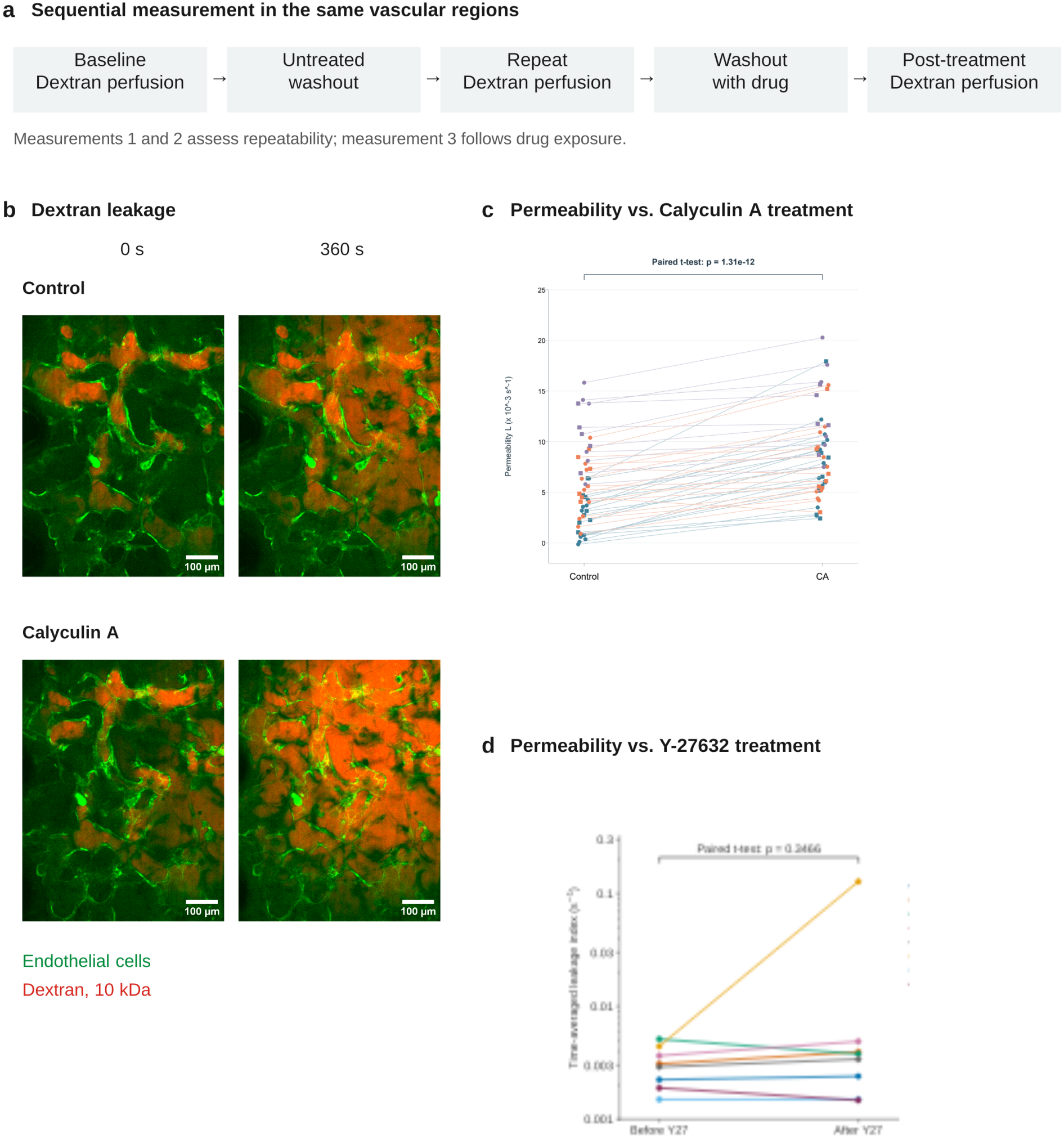
Acute perturbation of BBB permeability.

After calyculin A treatment, apparent dextran permeability increased from 0.00548 to 0.00897 cm/s (Fig. 2B&C). In a separate paired experiment, Y-27632 (10 μM for 10 min) produced no detectable change in permeability under the tested conditions (Fig. 2D).

These results show that pharmacological activation of contractility increased BBB permeability. However, the negative result of force inhibition does not exclude the possibility that the measured change of permeability is below the assay’s sensitivity.

We next examined the endothelial junctions to determine whether leakage was accompanied by structural remodeling.

### 3 Calyculin A remodels and disrupts endothelial adherent junctions

We performed live imaging of VE-cadherin before and during calyculin A treatment to examine a potential structural basis for increased permeability. Junctions changed from relatively smooth contours to irregular, zigzag configurations, with local VE-cadherin-positive segments oriented more nearly perpendicular to the mean cell–cell interface (Fig. 3A). This morphology was reported as focal adherent junctions which was connected actin and vinculin during contractility-regulated remodeling [20]. Our observation of the focal adherent junction correlates with the increased force in the endothelial cells.

**Figure 3.**
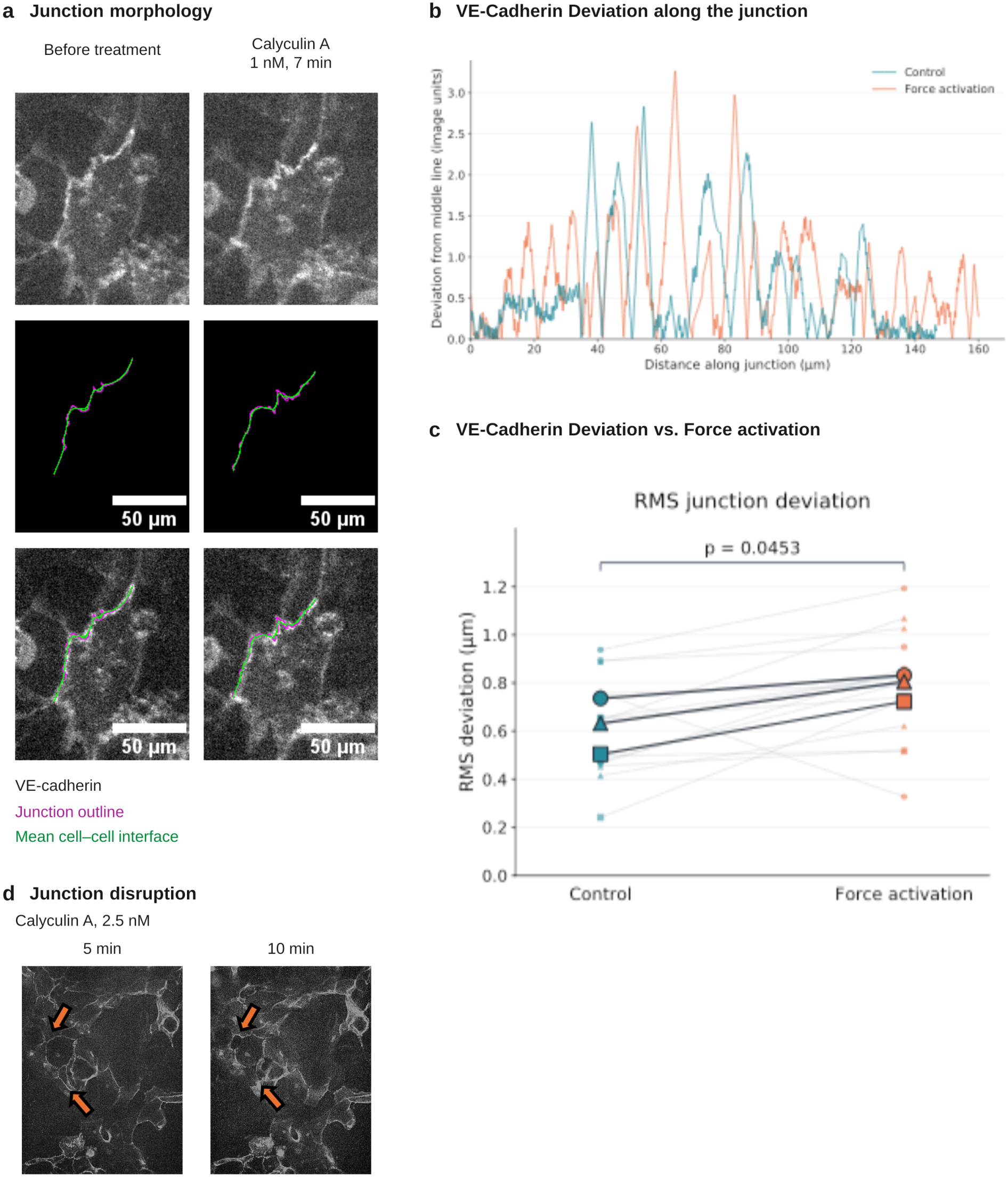
Calyculin A alters endothelial junctions.

To quantify junctional irregularity, we traced each VE-cadherin contour and measured its deviation from a smoothed centerline representing the local course of the cell–cell interface (Fig. 3B). The root-mean-square (RMS) deviation summarizes the magnitude of these local excursions in micrometers, gives greater weight to larger deviations, and averages over the analyzed contour length. It therefore captures geometric irregularity without treating the overall curvature of an interface as equivalent to local zigzag remodeling. RMS deviation was significantly higher after calyculin A treatment than in the paired control condition (Fig. 3C).

At a higher calyculin A concentration (2.5 nM), live imaging showed loss of junctional continuity and separation of neighboring endothelial cells as their borders retracted toward the cell interiors (Fig. 3D; Supplementary Video 2). Residual VE-cadherin-positive strands were oriented approximately perpendicular to the direction of membrane retraction. These observations are consistent with junctional disruption accompanying the permeability response, but do not establish the magnitude of force or prove that junctional failure caused the measured leakage.

### 4 ROCK inhibition has stage-dependent effects on vascular network formation

We next asked whether inhibiting contractility-related signaling had different effects during initial vascular assembly and after lumens had formed. This distinction is relevant to building perfusable networks and to understanding how vascular growth and repair may respond to the timing of an intervention. Y-27632 (10 μM) was applied during days 0–4, 1–2, 2–3, or 3–4 after cell seeding, and compared with untreated controls (Fig. 4A).

**Figure 4.**
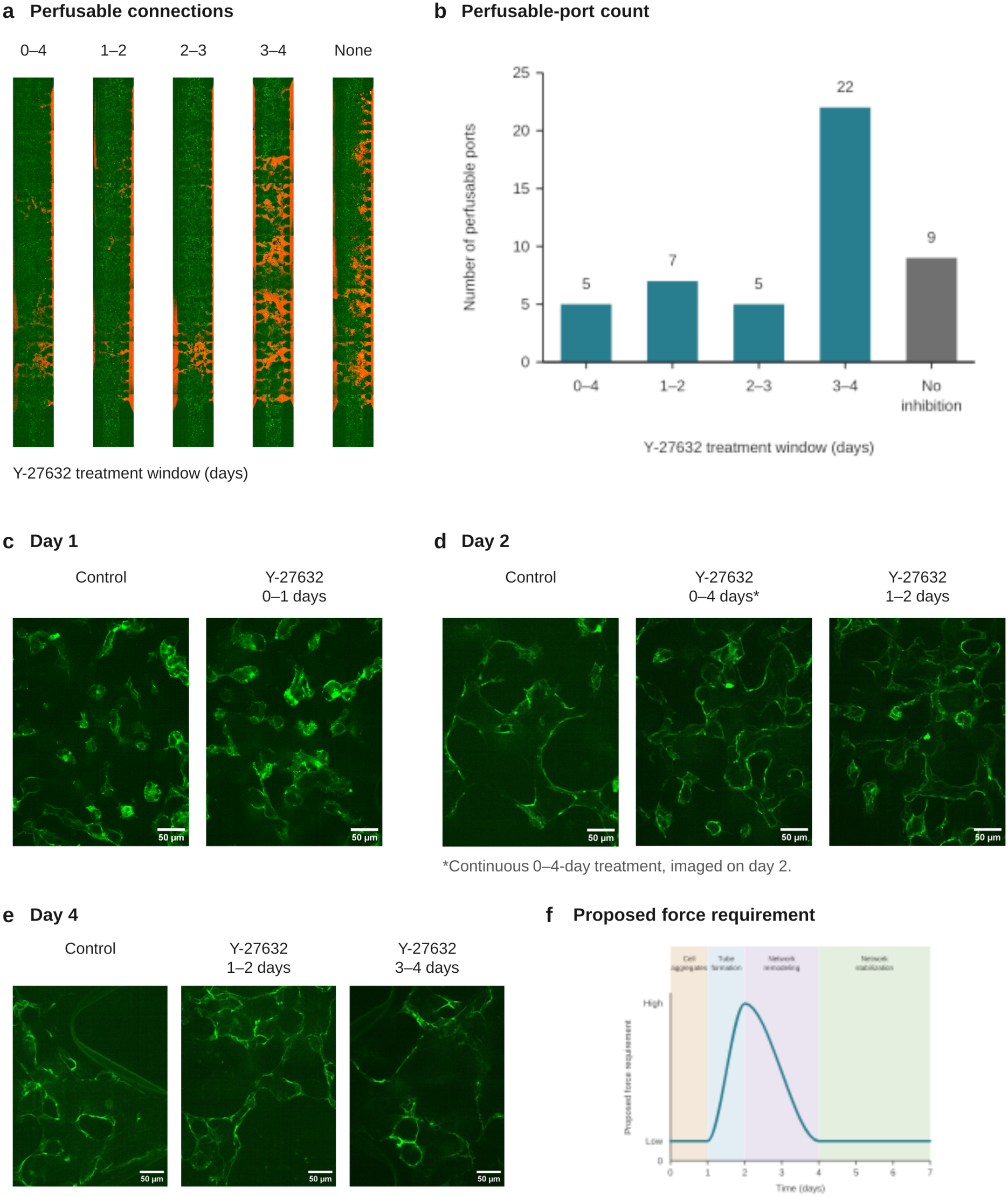
Stage-dependent effects of ROCK inhibition.

Network perfusability was assessed by counting perfusable ports connecting the vascular network with the medium channels. Port count provides a device-level measure of functional access to the network; it is not a count of individual vessels. The numbers of perfusable ports at day 5 were measured by perfusion of fluorescent dextran.

Treatment during days 3–4 yielded the greatest number of perfusable ports, whereas early treatment reduced port counts relative to control (Fig. 4B). These results indicate that the response to ROCK inhibition depends on the stage of network assembly.

Time-resolved imaging showed that endothelial cells aligned and contacted one another during days 0–1, forming small multicellular aggregates containing fewer than 10 cells before a connected vascular network became evident (Fig. 4B). There is no apparent difference in the Y-27632-treat group when imaged on day 1. By day 2, control cultures contained hollow tubes with relatively smooth, continuous walls and apparent diameters of approximately 10–150 μm (Fig. 4C). In contrast, Y-27632-treated cultures imaged on day 2 showed smaller, irregular tubular structures with poorly resolved inner and outer boundaries.

After drug washout at the end of the respective treatment windows, irregular vessel morphology remained evident on day 5. The irreversibility indicates that the force inhibition at early stage of vessel formation is not compensable by washout and regain of the force. In contrast, treatment during days 3–4 preserved wall morphology resembling that of controls while increasing the number of perfusable ports (Fig. 4D). Together, the observations identify the period before day 2 as a sensitive window for initial tube organization and days 3–4 as a window in which ROCK inhibition can favor network perfusability. Contractility-dependent cell rearrangement or matrix remodeling may contribute to the early requirement, whereas reduced junctional or network destabilization may contribute to the later benefit. These mechanisms remain hypotheses because matrix remodeling and force were not measured directly.

## Discussion

This study links perturbations of contractility-related pathways to both barrier behavior and the assembly of a self-organized human BBB microvascular network. In established networks, calyculin A increased apparent dextran permeability and was accompanied by VE-cadherin remodeling, with junctional separation at a higher concentration. During network formation, ROCK inhibition had opposing effects depending on timing: early exposure impaired tube organization and reduced perfusable connections, whereas exposure during days 3–4 increased perfusable-port counts. These findings support distinct requirements for contractility-related signaling during initial assembly and subsequent maintenance of network connectivity.

The junction-imaging results provide a structural link between the pharmacological perturbation and barrier disruption. An increase in RMS deviation indicates greater local irregularity of VE-cadherin contours, while the higher-dose movies show overt separation of cell borders. However, irregular junction geometry need not represent failure by itself. Focal adherens junctions can participate in adaptive remodeling, and vinculin recruitment can protect remodeling junctions from opening [20]. Establishing the sequence from increased tension to remodeling, separation, and tracer leakage will require concurrent measurements with sufficient spatial and temporal resolution, together with interventions that test this causal relationship.

The formation experiments suggest that reducing contractility-related signaling can be unfavorable before lumen organization but favorable after initial tubes have formed. This interpretation is consistent with developmental evidence that coordinated actomyosin activity supports endothelial shape changes during lumen formation [12]. In the present fibrin model, early inhibition may interfere with cell rearrangement, lumen organization, or matrix remodeling; later inhibition may reduce disruptive forces at cell contacts. Alternative effects on adhesion, migration, proliferation, survival, or network–channel connections remain possible. Moreover, greater perfusable-port counts do not by themselves demonstrate lower permeability or more complete BBB differentiation. Distinguishing these outcomes will be important when optimizing the timing of treatment.

Pharmacological perturbation offers temporal control and tests contractility-related pathways more directly than changing a complex upstream condition such as inflammation or matrix stiffness. It is nevertheless not selective for mechanical force. Calyculin A affects PP1/PP2A-dependent phosphorylation across multiple substrates, and ROCK regulates functions beyond actomyosin contraction. Whole-chip exposure also leaves the contributions of endothelial cells, pericytes, and astrocytes unresolved. Timed ROCK knockdown using siRNA is being pursued as a complementary approach; these ongoing experiments are not included in the present conclusions. Knockdown onset, duration, and recovery will need to be measured because siRNA does not provide an immediate temporal switch, and genetic pathway perturbation also cannot by itself separate mechanical from biochemical effects.

Several measurement limitations constrain interpretation. Matrix fluorescence can increase through vascular leakage as well as diffusion or convection from the medium channels. This is particularly relevant to the AIM-chip geometry, given the micro-/macro-device comparison in the reference protocol [18]. We therefore report apparent permeability. Repeated measurements at the same location reduce some sources of between-region variability, but treatment-induced changes in vascular geometry, perfusion, or side-channel transport could still affect the estimate. The fixed treatment order also requires consideration of time-dependent drift beyond the initial washout control. Finally, dextran leakage does not assess receptor-mediated transport, substrate-specific transcytosis, or active efflux, and cannot establish the full transport phenotype of the BBB.

The absence of direct force measurements is a further central limitation. Changes in permeability, junction shape, and port counts establish functional and structural responses to pathway perturbation, but do not quantify basal force, the force increment produced by calyculin A, or force reduction during Y-27632 exposure. Combining these assays with calibrated force measurements would allow the timing and magnitude of mechanical changes to be related to vascular outcomes. Likewise, the lack of a detectable acute permeability response to Y-27632 does not establish low basal force or dispensability of contractility; residual activity, incomplete inhibition, alternative pathways, assay sensitivity, and the observation interval may all contribute.

Despite these limitations, the stage dependence provides a practical basis for testing timed interventions in engineered BBB networks. It also motivates examining whether disease-associated changes in contractility alter the barrier through physical remodeling in addition to biochemical signaling. Relevance to vascular development, post-injury repair, or tumor-associated angiogenesis will require testing in those specific contexts; the present results identify timing as a variable to investigate rather than establish a therapeutic strategy.

## Conclusion

Using a perfusable, self-assembled human BBB microvascular model, we found that calyculin A increased apparent dextran permeability and remodeled endothelial adherens junctions, with junctional disruption at a higher dose. ROCK inhibition impaired initial tube organization when applied before day 2, whereas treatment during days 3–4 increased perfusable connections. These findings support stage-dependent effects of contractility-related signaling on vascular assembly and barrier behavior. They can guide the timing of interventions in engineered BBB models and motivate investigation of mechanical contributions to disease-associated vascular dysfunction. Direct force measurements and causal junctional studies are needed to establish the underlying mechanism.

## Methods

### Cell sources and expansion

Primary human brain microvascular endothelial cells were obtained from Angio-Proteomie, and primary human astrocytes and brain vascular pericytes from ScienCell Research Laboratories. Cell catalog and lot numbers, donor information, and experimental passage ranges were 4–7. For expansion, the endothelial supplier recommends complete Endothelial Growth Medium (cAP-02; 10% serum and growth supplements) on Quick Coating Solution-treated vessels, with medium replacement every 2–3 days [23]. ScienCell recommends Astrocyte Medium (1801) and Pericyte Medium (1201), respectively, on poly-L-lysine-coated vessels (2 μg/cm^2^) at 37 °C and 5% CO_2_; cells are passaged near 90–95% confluence [24, 25].

### Microvascular network assembly

Networks were assembled in commercial AIM Biotech chips using the primary-HBMEC variant of Hajal et al.’s protocol [18]. Equal volumes of HBMEC, pericyte, and astrocyte suspensions were combined with fibrinogen/thrombin and loaded into the central gel channel. The protocol yields final densities of 6 × 10^6^, 0.5 × 10^6^, and 1 × 10^6^ cells/mL, respectively, in 3 mg/mL fibrin with 3 U/mL thrombin. Medium was supplemented with 50 ng/mL VEGF during days 0–4, and endothelial cells were added to the medium–gel interfaces on day 4. Aprotinin 10 nM was added to limit excessive fibrin degradation. Networks were maintained to day 7 for permeability measurements. The volume difference between the medium channels are 100 µL.

### Pharmacological perturbations and treatment windows

Calyculin A was used at 1 nM for permeability measurements and junction-remodeling imaging, and at 2.5 nM for the higher-dose junction-disruption experiment; exposure times were 10 minutes. Acute ROCK inhibition used Y-27632 at 10 μM for 10 min. For formation experiments, day 0 was the day of cell seeding, and Y-27632 (10 μM) was applied during days 0–4, 1–2, 2–3, or 3–4. The day-2 image of the day 0–4 group was acquired during continuous treatment, which continued through day 4. Medium was replaced with drug-free medium at the end of each treatment window, and selected cultures were followed to day 5.

### Repeated permeability assay

Dextran-647 (10 kDa; 0.1 mg/mL) was perfused through established networks. The same regions were measured during three sequential perfusions: baseline, reperfusion after an untreated washout, and reperfusion after washout with the designated drug. Washout used BBB medium for 10 min; drug exposure lasted 10 min. Perfusion pressure or reservoir-height difference was 100 µL. The untreated repeat measurement assessed washout-associated change, and the second measurement served as the immediate pretreatment baseline.

Apparent permeability was calculated with the fluorescence/vascular-geometry method of Hajal et al. [18]. Fitting window was chosen at30 µm, lumen and matrix segmentation by live imaging of VE-Cadherin in endothelial cells. Multiple regions were retained as observations nested within each independent chip.

### Confocal imaging

Three-dimensional confocal z-stacks and time-lapse images were acquired using Olympus IX81 with a spinning-disk confocal 10X objective for permeability measurement. 20X objective was used for remodeling of VE-Cadherin. VE-cadherin fluorescence in endothelial cells was collected in the green/FITC channel, and dextran-647 fluorescence in the far-red/Cy5 channel. For quantification of vessel geometry, three-dimensional confocal z-stacks images were acquired using Zeiss LSM 880 confocal microscope. Orthogonal views and 3D reconstructions were performed in Zen 3.1 to assess lumen morphology.

### VE-cadherin junction geometry

Junctions were traced as open line regions of interest in calibrated XY images and analyzed with the custom Fiji/ImageJ macro VE_cadherin_combined (version 3.1). Traces were resampled at approximately uniform physical arc-length spacing (requested step 0.1 μm). A smoothed centerline was generated by Gaussian-weighted local linear regression of x(s) and y(s), using a smoothing scale σ = 5 μm along the traced contour and a ±3σ neighborhood. No end trimming was applied. At each sampled point, the unsigned shortest point-to-segment distance to the smoothed centerline was calculated. RMS deviation was computed as:

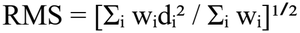

Here, d_i_ is the nearest distance in micrometers and w_i_ is the trapezoidal integration weight (0.5 at the two endpoints and 1 elsewhere). This weighting averages squared distance over the uniformly sampled original contour. The same smoothing and sampling settings were used across conditions.

